# Ultra-short exon discovery reveals an overlooked layer of transcript diversity and complex *RPS24* splicing

**DOI:** 10.64898/2026.12.11.773398

**Authors:** Varun Gupta, Brian Kosmyna, Matthew J. Gamble, David Shechter, Jonathan R. Warner, Charles C. Query

**Affiliations:** Department of Cell Biology, Albert Einstein College of Medicine, Bronx, NY 10461, USA; PTC Therapeutics, Inc., Warren, NJ 07059, USA; Department of Molecular Pharmacology, Albert Einstein College of Medicine, Bronx, NY 10461, USA; Department of Biochemistry, Albert Einstein College of Medicine, Bronx, NY 10461, USA

**Keywords:** Alternative splicing, *RPS24*, micro-exons, ultra-short exons, tissue-specific splicing, ribosome heterogeneity

## Abstract

Ultra-short exons are difficult to detect using standard RNA-seq pipelines and are poorly characterized. We developed a computational framework that combines a pseudogene-masked reference genome with a modified two-pass STAR alignment with an insertion-signature workflow to identify ultra-short exons. Within this framework, we implemented both annotation-assisted and annotation-independent approaches that detected candidate micro-exons through characteristic insertion signatures in read alignments and subsequent splice-junction validation. This genome-wide approach identified 21 high-confidence 3-nt micro-exons and 5 high-confidence 2-nt micro-exons. Application of this approach to ribosomal protein (RP) gene transcripts revealed unexpected alternative splicing in human RP gene *RPS24*, including a 3-nt micro-exon missed by conventional mapping pipelines. This 3-nt exon is phylogenetically conserved, exhibits tissue-specific inclusion across human and mouse that is repressed by SRSF1 binding in some cell types, and is supported by ribosome-profiling footprints consistent with translation. These results demonstrate that ultra-short coding exons can diversify ribosomal protein isoforms and provide a computational framework to detect ultra-short exons overlooked by conventional RNA-seq analyses.

**Graphical Abstract:** 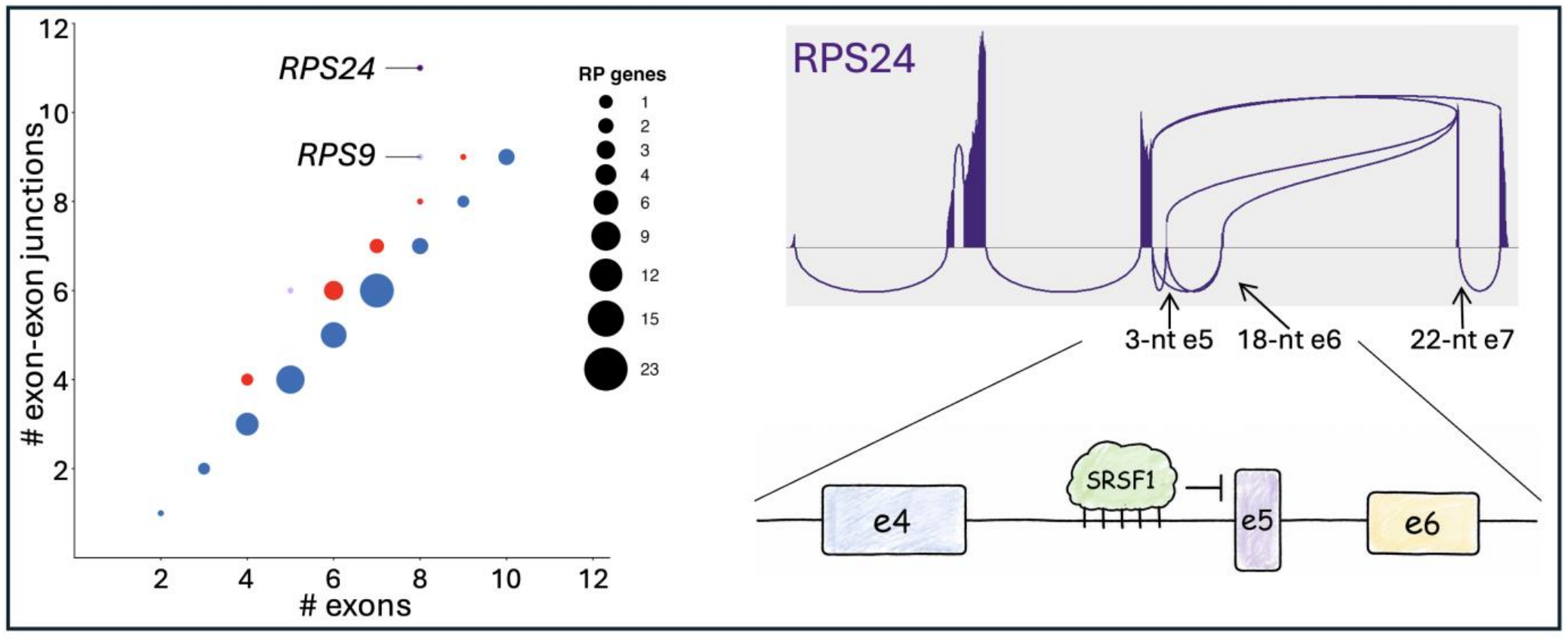

## INTRODUCTION

The determination of the eukaryotic ribosome structure more than fifteen years ago initiated a sustained effort to understand sources of ribosome diversity. Although ribosomes are often viewed as uniform molecular machines, accumulating data suggest that subtle compositional variations, whether in protein content, rRNA sequence, or post-translational modifications, may have significant functional consequences (reviewed in Ferretti and Karbstein, 2019; Norris et al., 2021; Gay et al., 2022; Ni and Buszczak, 2023). These differences fall broadly into three categories: (1) the presence of alternative isoforms of ribosomal proteins (RPs), (2) the partial or complete absence of specific RPs, and (3) chemical modification of RPs, such as phosphorylation, acetylation, methylation, or SUMOylation. Together, these forms of variation comprise emerging models of ribosome heterogeneity, in which distinct ribosome populations may preferentially translate specific subsets of mRNAs.

Each cell contains ∼5-10 million ribosomes (reviewed in Emmott et al., 2019). RP genes are among the most highly expressed transcripts in RNA-seq datasets. This extraordinary read depth provides unusual sensitivity for detecting rare RNA-processing events, making RP transcripts a powerful system for surveying alternative splice events that might be difficult to detect or easily missed in lowly expressed genes.

However, mapping raw RNA-seq reads to RP genes is complicated by the presence of extensive families of processed pseudogenes that share high sequence similarity with authentic RP ORFs. Of approximately 11,000 annotated pseudogenes in the human genome, nearly 2,500 belong to RP pseudogenes (**Fig. 1b**) that are highly homologous to the ORFs of authentic RP genes. Mapping RNA-seq reads to RP genes poses a bioinformatic challenge because sequencing reads can map either to the authentic RP gene or to multiple RP pseudogenes. Standard aligners discard such multimapping reads, leading to systematic underestimation of true RP transcript abundance. To address this problem, we demonstrated that RP pseudogenes lack hallmark promoter-associated chromatin marks and are not detectably transcribed, allowing us to develop a pseudogene-masking strategy where RP reads map with high confidence to their authentic source (Gupta and Warner, 2014).

**Figure 1.**
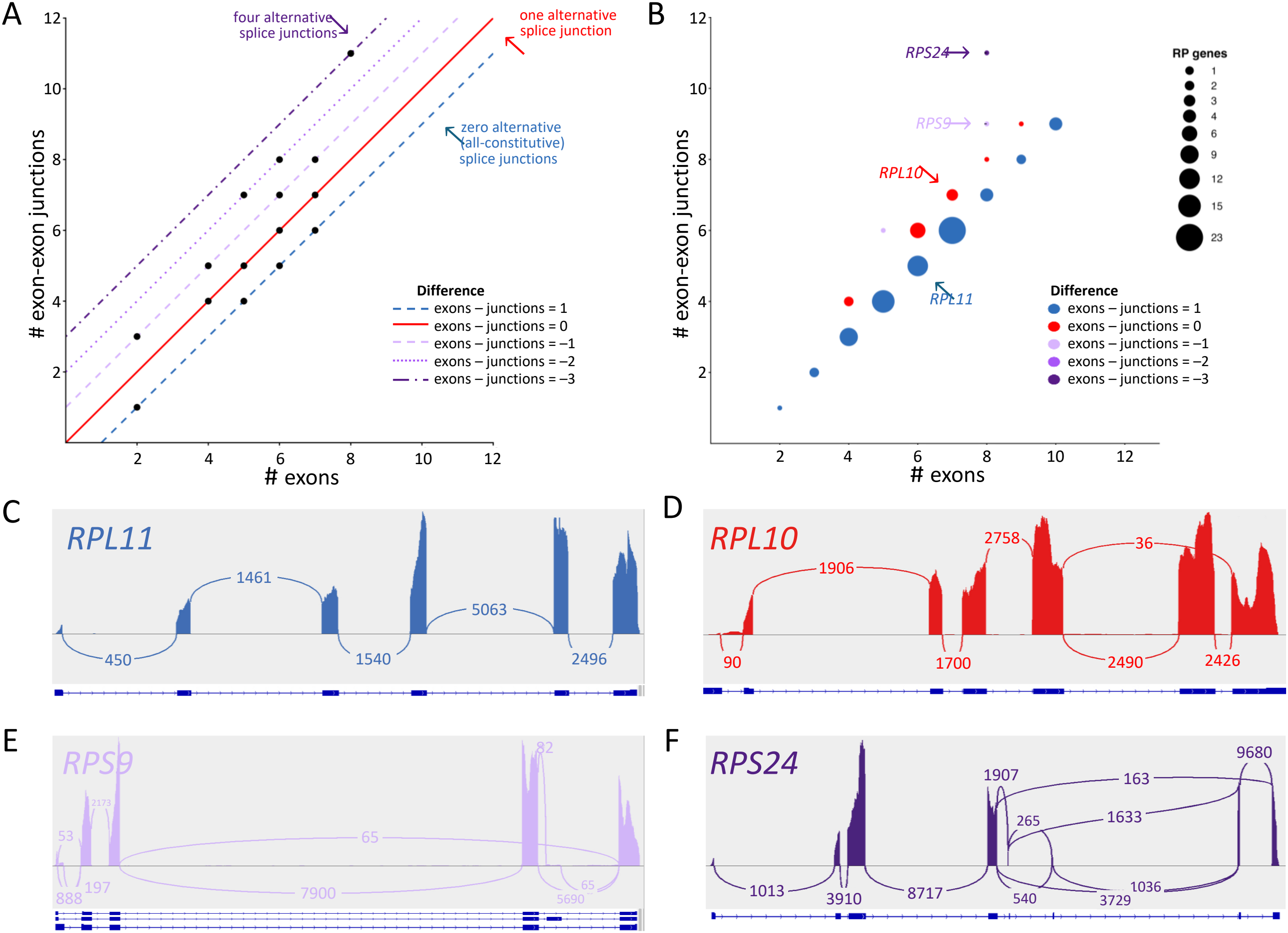
Exon-exon junctional distribution identifies one unusually spliced RP transcript – *RPS24*. (A) Theoretical distribution of constitutive and alternative splicing as visualized by # of exon-exon junctions vs # of exons. Blue dotted line indicates constitutive splicing; all others represent transcripts containing alternative splice events. Specifically, these plots highlight exon skipping events; any internal 5’ or 3’ splice site increases both the number of exon-exon junctions and the number of exons. (B) Representation of alternative events in all RP (and RP-like) gene transcripts. The size of each circle indicates the number of RP genes with that characteristic. Combined data from all tissues in Schroth body map (Schroth, 2011). (C-F) Sashimi plots showing sequencing coverage and exon-exon junctional read depth for genes that represent four different diagonals shown in panels A and B: *RPL11*, blue diagonal; *RPL10*, red diagonal; *RPS9*, light purple diagonal; and *RPS24,* dark purple diagonal.

Whereas typical exon length ranges from 110-130 nts, micro-exons, typically 3-30 nts long, represent a distinct class of short exons regulated by specialized mechanisms (Ustianenko et al., 2017). Micro-exons are most extensively characterized in neurons, where, unlike typical exons that depend upon SR protein binding to exonic splicing enhancer (ESE) sequences to stabilize U1 and U2 snRNP binding, they instead depend on upstream intronic splicing enhancers (ISE) (Irimia et al., 2014; Gonatopoulos-Pournatzis et al., 2018). Here we use *ultra-short exon* to refer specifically to exons of ≤3 nt, whose lengths present distinct computational problems for splice-junction detection. The authenticity of an exon should be verified by transcriptome evidence, sequence strength, surrounding splicing regulatory elements, and, if within the CDS, ribosome profiling data.

Here, we report the characterization of a 3-nt micro-exon in *RPS24*, enabled by a modified RNA-seq alignment strategy that overcomes multimapping due to pseudogenes. We extend our alignment strategy to overcome mapping challenges associated with ultra-short exons. The *RPS24* 3-nt exon (e5), along with two additional micro-exons (e6 and e7), contributes to multiple *RPS24* splice isoforms with tissue-specific patterns and evolutionary conservation. Unlike regulation of neuronal micro-exons, *RPS24* e5 does not have a recognizable external splicing enhancer but instead is repressed by adjacent binding of SRSF1 in some tissues. Lastly, transcripts containing internal stop codons in micro-exons e6 and e7 escape nonsense-mediated decay (NMD) due to their proximity to the terminal exon-exon junction; we propose that this distance constraint maintains their evolutionary conservation as short exons.

## MATERIALS & METHODS

### RNA-Sequencing Datasets

FASTQ files containing raw sequencing reads were downloaded from BodyMap 2.0 dataset (Schroth, 2011), ArrayExpress (www.ebi.ac.uk/arrayexpress/) accession number E-MTAB-2836 (Habuka et al., 2015; Uhlen et al., 2015), and other publicly available datasets from Gene Expression Omnibus (GEO; Barrett et al., 2013). TCGA tumor and matched normal RNA-seq datasets were accessed via the GDC Data Portal (Heath et al., 2021)(dbGAP project #30097). Single 150bp reads showing inclusion of *RPS24* e4-e5-e6-e7-e8 were originally observed in WT A549 cells (Maron et al., 2021). All datasets were processed uniformly using the custom mapping strategy described below to ensure consistent detection of micro-exons.

### Custom *in silico* Reference Genome

The hg19 and mm9 reference genomes were downloaded from GENCODE (Harrow et al., 2012; Mudge and Harrow, 2015; Frankish et al., 2019). A list of RP pseudogenes was derived from the psiDR database (http://pseudogenes.org/psidr/) and was converted to a BED file. BEDTools utility *maskFastaFromBed* (Quinlan and Hall, 2010) was used to replace each pseudogene sequence in hg19 with a stretch of “N” characters. This masking strategy prevents RNA-seq reads derived from authentic RP transcripts from misaligning to pseudogenes, thereby improving read uniqueness and quantification accuracy. Analyses comparing masked vs. unmasked alignments were performed using identical STAR parameters to ensure that the effects observed were attributable solely to pseudogene masking.

### Mapping Strategy to Identify Novel Micro-Exons

Mapping of raw sequencing reads was carried out using STAR aligner (Dobin et al., 2013). We introduced modifications to the conventional transcriptome mapping pipelines to account for the presence in the genome of >2,500 pseudogenes that are highly homologous to the ORFs of authentic RP genes, but, by the criteria of Pol II/H3K4Me3/H3K27Ac chromatin signals, appear not to be transcribed to an appreciable extent (**Fig. 5a**)(Gupta and Warner, 2014). When these pseudogenes were masked before transcriptome mapping, a substantially greater number of reads was identified as the products of authentic RP genes (**Fig. 5c**).

An additional mapping problem involves genes that carry extremely short exons. The usual mapping protocols require an overhang of ≥5 bases to stitch the two exons together. This avoids numerous false calls but also misses certain authentic ones. To avoid this problem, the STAR 2-pass mapping pipeline (**Fig. 6**) highlights previously unidentified (novel) splice junctions from the first round of mapping and adds them to a list of annotated junctions. Then, in a second round of mapping, novel splice junctions along with annotated splice junctions are used as a database of splice junctions, which detected an abundant transcript of the *RPS24* gene that carries an exon of just 3 nucleotides at position chr10:79,797,197-79,797,199 (hg19 coordinates). STAR aligner outputs a splice junction file in addition to BAM and read-count files. This splice junction file was computationally processed using a custom-based Perl script to provide 5’ and 3’ splice site usage for every junction. For a 3-nucleotide micro-exon, this represents an inclusion level of the exon that was calculated across several tissues and cell lines, which was then used to obtain transcript levels of different *RPS24* isoforms. The custom Perl script to detect 5’ and 3’ splice site usage is available upon request.

### TCGA Splicing Analysis

The results published or shown here are in whole or part based upon data generated by the TCGA Research Network. BAM files were downloaded from GDC 2.0 (Heath et al., 2021) from TCGA for 33 different tumor types. Raw reads were extracted from the BAM files and remapped to a pseudogene-masked hg19 genome using the mapping strategy described above. Percent-spliced-in (PSI) values for *RPS24* micro-exon e5 were computed for every sample. All TCGA analyses were performed in compliance with TCGA and dbGAP publication guidelines (Mailman et al., 2007; Tryka et al., 2014).

### Ribosome Profiling Analysis

Ribosome profiling datasets for human MCF7 cells, human ESCs, and mouse heart were downloaded from GEO or NCBI SRA (GSE96643, GSE100007, SRR8874824). Reads were trimmed to remove adapters and aligned using STAR with parameters optimized for ∼28–30 nt footprints. Ribosome occupancy across the *RPS24* locus was quantified using RPM-normalized coverage.

### RT-PCR and Sanger Sequencing

Total RNA was extracted from mouse heart (gift of Richard Kitsis, Einstein) and thymus (gift of Michael Wilkockson, Einstein) tissues, treated with DNase I, and reverse-transcribed using an anchored oligo-dT primer (IDT dT-22). PCR amplification across exons e4 to e8 was performed using exon-specific primers designed to detect isoforms with or without micro-exon inclusion. PCR products were gel-purified and subjected to Sanger sequencing (Einstein Genomics Core) to confirm exon-exon junctions. Sequencing chromatograms were manually inspected to verify the presence of the 3-nt micro-exon e5.

### Statistical Analysis

All statistical analyses and data visualizations were performed using R. Micro-exon inclusion levels were calculated as percent spliced-in (PSI) based on the reads supporting micro-exon inclusion and exclusion. Mean and median PSI values were calculated to summarize micro-exon inclusion across normal tissues and tumor types. Boxplots were generated using the ggplot2 package to show the distribution of PSI values across samples (Wickham, 2016). Tissues and tumor types were ordered by their median PSI values. Heatmaps were generated using the pheatmap package (v1.0.13)(Kolde, 2025), and hierarchical clustering was used to identify similar patterns of micro-exon inclusion across tissues.

## RESULTS

### A survey of highly expressed ribosomal protein genes identifies *RPS24* as an alternatively spliced outlier

Although 90-95% of human genes are alternatively spliced (Pan et al., 2008; Wang and Burge, 2008), RP genes are generally thought to be constitutively spliced, consistent with the essential and conserved nature of the ribosome. To evaluate potential alternative splicing for all 89 human RP (and RP-like) genes, we developed a visualization algorithm for the extent of alternative splicing that depicts the number of observed exon-exon junctions in RNA-seq datasets vs. the number of annotated exons (**Fig. 1a**). For constitutive splicing, the number of exon-exon junctions should equal the total number of exons minus one (blue dotted diagonal line in **Fig. 1a**). Any alternatively spliced transcripts lie on diagonals above this line, with genes showing the most alternative events being farthest above this diagonal. It is impossible for a transcript to lie below the blue diagonal.

We used this algorithm to compare the number of annotated RP exons to the number of observed RP exon-exon junctions in RNA-seq datasets, compiled across all Schroth body map tissues (Schroth, 2011) (**Fig. 1b**) and for individual tissues (**Fig. 2**). Constitutive splicing represents the vast majority of RP gene transcripts (**Fig. 1b**, blue dots). Deviations from this pattern indicate alternative splice events; specifically, every diagonal on the junctional distribution plot represents a different number of alternative events (**Fig. 1a**). 72 RP (and RP-like) genes followed the expected constitutive pattern, i.e. no alternative splice events (e.g., *RPL11*; **Fig. 1c**), and 13 RP (and RP-like) genes exhibited a single alternative splice junction (e.g., *RPL10*; **Fig. 1b**, red data points; **Fig. 1d**). Three genes, *RPL27*, *RPL7L1*, and *RPS9* have two alternative splice events (e.g., *RPS9*; **Fig 1b**, light purple dots; **Fig 1e**). In contrast, *RPS24* was an outlier, displaying extensive alternative splicing downstream of exon 4 (**Fig. 1b**, purple data point; **Fig. 1f**); in this case, it has four alternative splice events. This unexpected complexity prompted a detailed investigation of *RPS24* splicing, described below.

**Figure 2.**
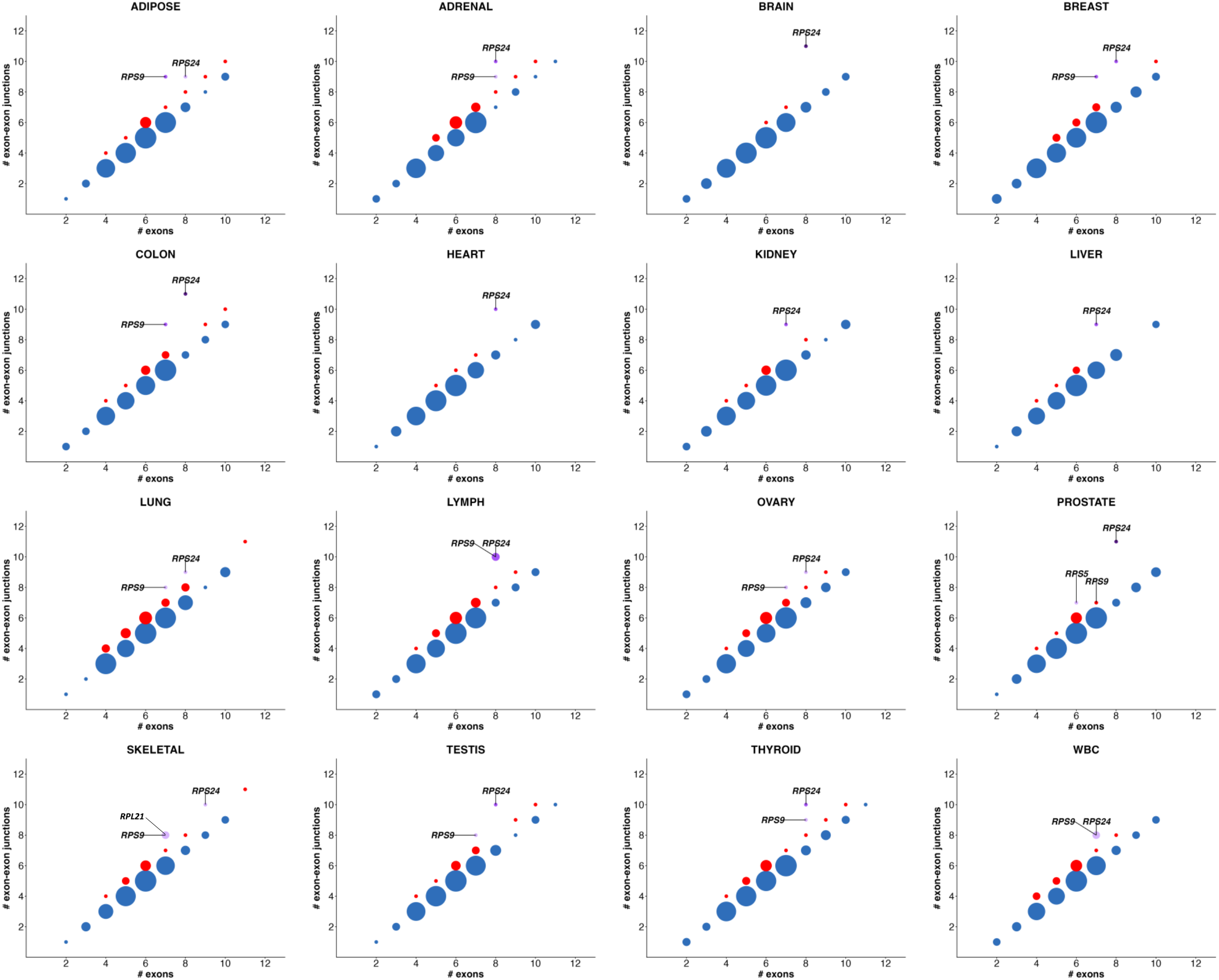
Tissue-specific complexity of splice events in RP genes. The number of exons in each ribosomal protein (RP) gene is plotted against the number of detected exon–exon junctions (as in Fig. 1). Selected RP genes (*RPS24*, *RPS9*, *RPS5*, and *RPL21*) are labeled. Notably, *RPS24* consistently exhibits a higher number of exon–exon junctions than exons across all 16 tissues, highlighting its extensive alternative splicing (Schroth Body Map dataset).

Examination of individual tissues from the Schroth body map data revealed additional tissue-specific complexity of splice events in RP genes other than *RPS24*, although *RPS24* remained the most consistently complex (**Fig. 2**). For example, *RPS9* showed three alternative splice events in adipose, breast, and colon, whereas *RPS24* showed two, three and four events, respectively. In lung, both *RPS9* and *RPS24* had two alternative events. In lymph, both *RPS9* and *RPS24* showed three alternative events. In ovary, both showed two events. In prostate, *RPS5* showed two events, *RPS24* showed four events, and *RPS9* showed only one event. In skeletal, *RPS9*, *RPL21*, and *RPS24* showed two events; this includes 9 exons for *RPS24*, one of which is a continuation of e6 past its canonical splice site. In testis, *RPS9* showed two and *RPS24* three alternative events. In thyroid, *RPS9* again showed two events and *RPS24* three events. In WBC, both *RPS9* and *RPS24* showed two events. In summary, individual tissues show robust RP gene constitutive splicing (blue dots); a handful of RP genes show alternative splicing, with *RPS24* changing the most across tissues, followed by *RPS9* whose alternative splicing has previously been reported (Plocik and Guthrie, 2012). Notably, *RPS24* is the only RP gene with a detected 3-nt exon.

### *RPS24* contains a conserved 3-nt exon that contributes to complex alternative splicing

Tissue-specific splicing provides an independent test for exon inclusion. Consistent with exon e5 being an authentic exon, it exhibits strong tissue-specific regulation in both human and mouse. *RPS24* alternative splicing involves multiple combinations of inclusion or skipping of micro-exons e5, e6, and e7, producing six detectable splice isoforms (**Fig. 3a**).

**Figure 3.**
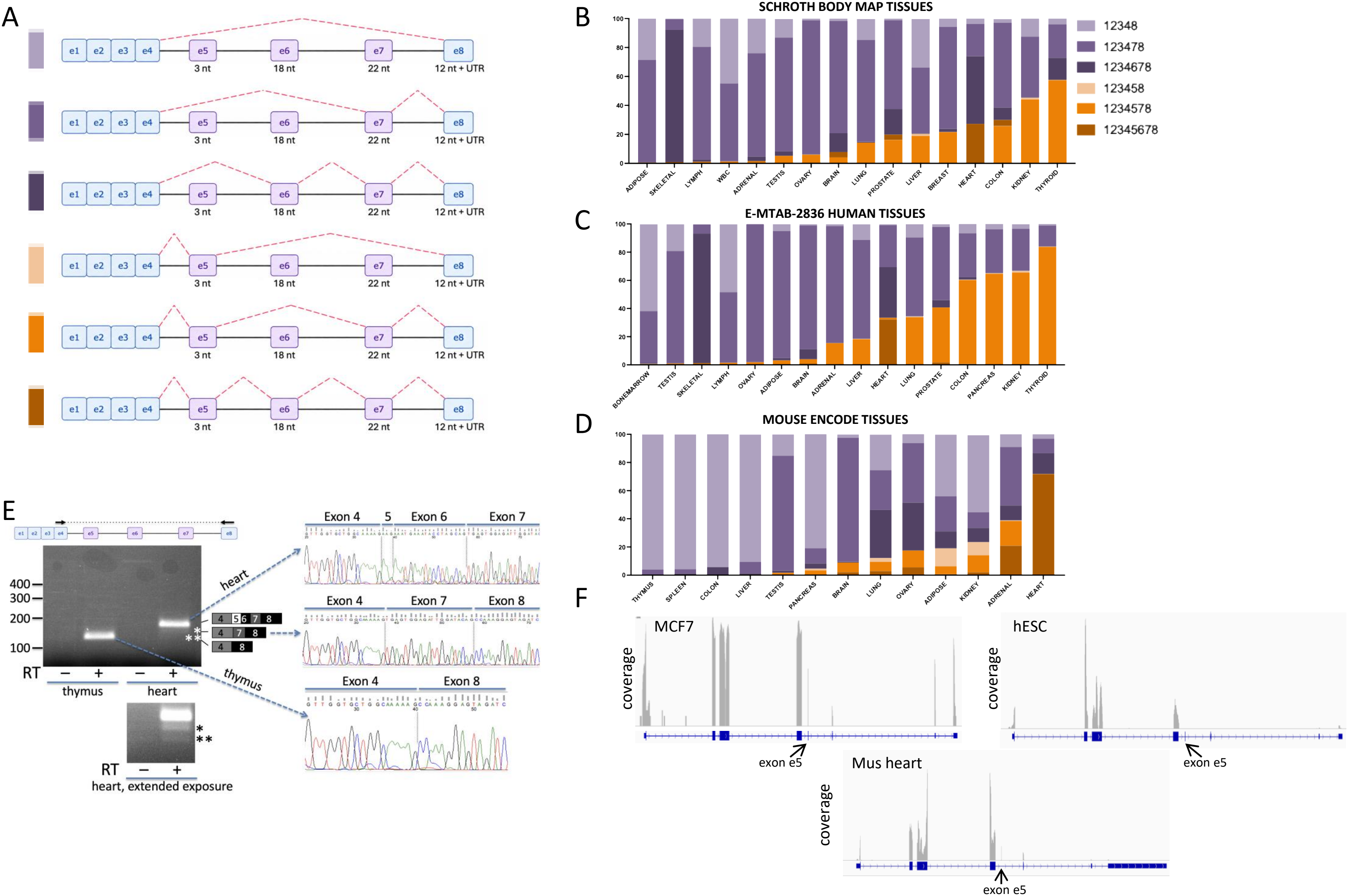
Tissue-specific splice isoforms of *RPS24* across human and mouse tissues. (A) Schematic representation of six possible splice isoforms of *RPS24*, generated through the alternative inclusion and exclusion of exons 5, 6, and 7, which are 3, 18, and 22 nt in length, respectively. Dashed red lines indicate exon–exon junctions. (B-D) Relative abundance of the six splice isoforms across human and mouse tissues using the Schroth Body Map (B), E-MTAB-2836 (C), and mouse ENCODE (D) datasets. Purple and orange shades represent isoforms excluding and including the 3-nt micro-exon (exon 5), respectively. (E) RT-PCR analysis of mouse *Rps24* splice isoforms in thymus and heart, followed by Sanger sequencing of the amplified products. The sequencing results confirm tissue-specific splicing patterns. An extended exposure of the heart RT-PCR products reveals additional low-abundance splice isoforms, consistent with panel D. (F) *RPS24* micro-exon e5 is translated. Ribosome profiling (RPF) and matched RNA-seq coverage across the *RPS24* locus in human MCF7 cells, mouse heart, and human embryonic stem cells (hESCs). Exon e5 inclusion is high in MCF7 cells and mouse heart but low in hESCs. Ribosome footprint density over exon e5 shows enrichment in MCF7 cells and mouse heart, but little or no enrichment in hESCs, consistent with tissue-specific exon inclusion.

For example, in normal human tissues, thyroid transcripts show maximum (60-80%) inclusion for e5, whereas ovary and testis include <5%, and skeletal muscle is nearly homogeneous (<1%) in skipping e5 (**Fig. 3b,c**). Moreover, human heart contains 30% fully spliced isoform (exons 12345678), by far the tissue with the most inclusion of all exons. These patterns are consistent in both Schroth body map and E-MTAB-2836 datasets (Schroth, 2011; Uhlen et al., 2015).

In mouse, thymus, spleen, colon, and liver show maximum exclusion (98%) of all the micro-exons (**Fig. 3d**)(mouse ENCODE: Stamatoyannopoulos et al., 2012). Mouse heart tissue, like human heart, contains the most fully spliced isoform, which is even more abundant (60%) than in human. Mouse ovary is not as homogeneous as in humans, whereas mouse testis is nearly as homogeneous as is human. Notably, e6 is never observed to splice directly to the terminal exon, constraining the number of isoform structures in both human and mouse tissues.

To independently validate the widely varying presence of e5, we performed RT-PCR on RNAs obtained from mouse tissues that had the most divergent inclusion/exclusion of micro-exon e5 from **Fig. 3d**, thymus and heart (**Fig. 3e**). Thymus exclusively showed one detectable band (exons 12348 by Sanger sequencing), whereas heart showed 3 detectable bands (exons 12345678, 123478, and 12348 by Sanger sequencing). Thus, direct sequencing confirmed the above bioinformatics analysis. Collectively from the above information, we conclude that *RPS24* mRNA transcripts include the 3-nt micro-exon e5 to widely varying extents in different tissues.

To determine whether the 3-nt micro-exon e5 is translated when included, we analyzed ribosome profiling datasets, which capture ∼28–30 nt footprints of actively translating ribosomes. We examined human MCF7 cells and mouse heart, both of which have high inclusion of exon e5, as well as human embryonic stem cells (hESCs), where e5 is largely skipped (**Fig. 3F**).

In MCF7 cells and mouse heart, ribosome footprint reads showed clear enrichment over exon e5, consistent with active translation of an e5-containing isoform (**Fig. 3F**). In contrast, hESCs displayed little or no detectable enrichment over e5, mirroring the exclusion of e5 observed in RNA-seq data. Together, these data support the conclusion that inclusion of the 3-nt micro-exon e5 results in incorporation of a single lysine residue into the RPS24 protein.

In tumor cells, the 3-nt micro-exon e5 is also highly tissue-specifically spliced, with kidney and thyroid showing high inclusion levels, whereas GBM, TGCT, LGG, PCPG, SARC, SKCM, and DLBC show almost complete exclusion of e5 (**Supplemental Fig. S1a**). In comparison with normal tissues (**Supplemental Fig. S1b**), PSI of exon e5 in tumors is much more heterogeneous.

### Genomic location of *RPS24* exon e5 and surrounding sequence motifs

Although the above analyses definitively support the presence of a 3-nt AAG exon (e5) in *RPS24* mRNAs, they cannot designate which AAG trinucleotide from the pre-mRNA contributes this exon. It could derive from any of 17 AAG trinucleotides located between e4 and e6 (**Fig. 4a**), so the genomic position of e5 must be inferred based on surrounding sequence elements.

**Figure 4.**
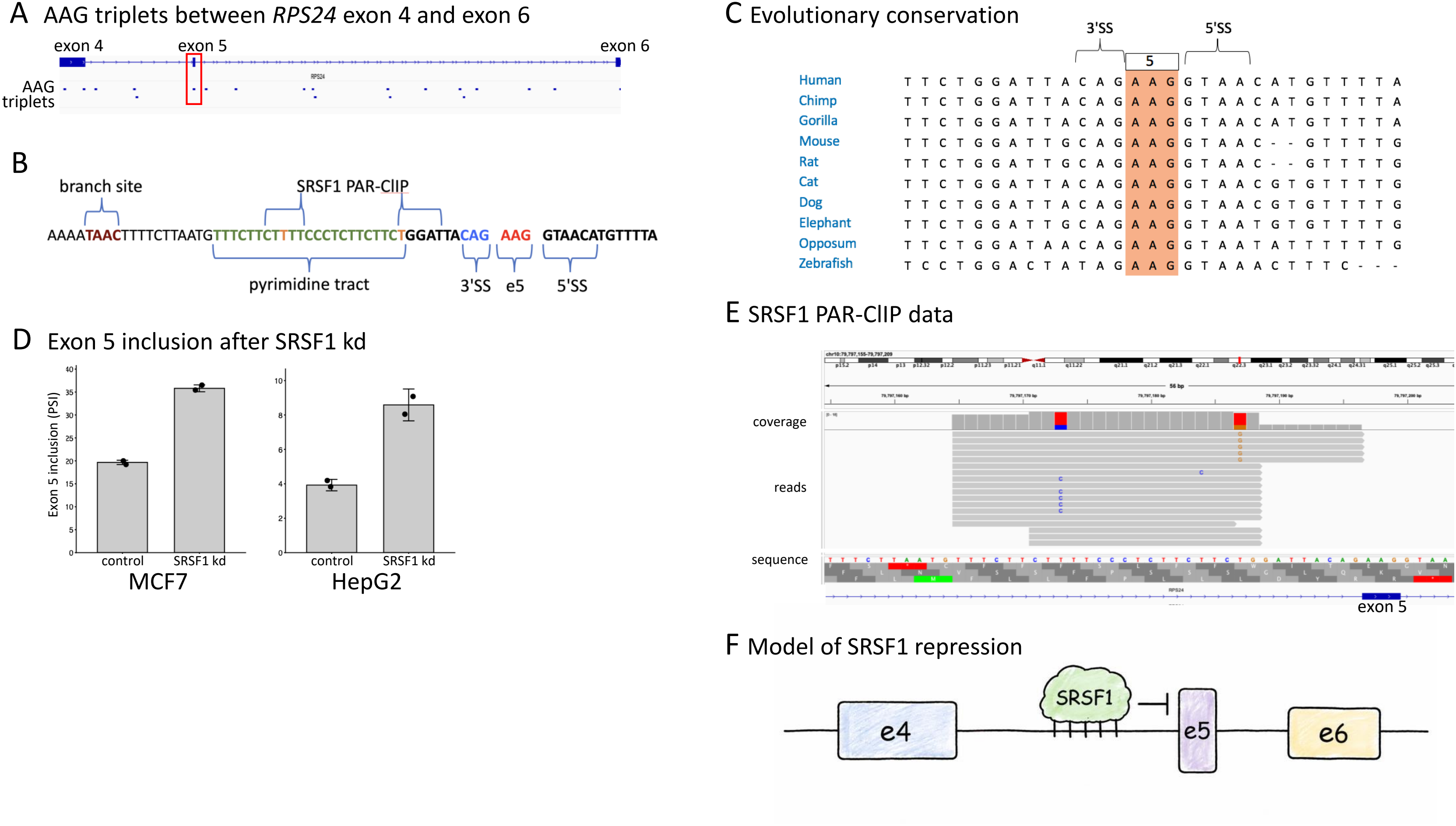
Genomic localization, evolutionary conservation, and SRSF1-mediated regulation of the 3-nt micro-exon in *RPS24*. (A) Genome browser (IGV) view showing the distribution of 17 candidate AAG trinucleotides (blue dashes) between exons 4 and 6 of *RPS24*. The red box highlights the genomic location of micro-exon e5. (B) Genomic sequence surrounding e5, showing the branch site, polypyrimidine tract, canonical 3′ and 5′ splice sites, and *SRSF1* binding sites identified by PAR-CLIP. (C) Multiple sequence alignment showing the evolutionary conservation of the 3-nt micro-exon (AAG) and its flanking splice-site sequences across vertebrate species. (D) Inclusion levels of e5 in control and *SRSF1* knockdown (KD) MCF7 and HepG2 cells. Depletion of *SRSF1* increases e5 inclusion from approximately 20% to 36% in MCF7 cells and from 4% to 9% in HepG2 cells. (E) Genome browser (IGV) view of *SRSF1* PAR-CLIP reads from HeLa cells showing *SRSF1* binding within the polypyrimidine tract and upstream 3′ splice-site region of e5. T-to-C and T-to-G substitutions are observed within regions corresponding to *SRSF1* recognition motifs. (F) Proposed model of SRSF1-mediated repression of e5 inclusion. Binding of SRSF1 upstream of e5 may interfere with U2AF and/or U2 snRNP recruitment, thereby promoting micro-exon skipping.

Of the 17 candidate AAGs, only one is flanked by canonical exon-defining features: a consensus branch sequence (TAAC), a robust pyrimidine tract (TTTCTTCTTTTCCCTCTTCTTCT), a CAG 3′ splice site, and a GTAACA 5′ splice site (**Fig. 4b**). Together, these features strongly support this site as the genomic source of exon e5.

Additional sequencing strategies could, in principle, assist in assigning the location of ultra-short exons. Co-transcriptional lariat sequencing (CoLa-seq) experimentally identifies branch sites genome-wide and could help validate exon locations (Zeng et al., 2022). However, available CoLa-seq data are limited to K562 cells, which show little or no inclusion of *RPS24* e5 (**Supplemental Table S1 and S2**) and thus do not inform its position in this case, although the CoLa-seq method may be a valuable resource for defining other ultra-short exons.

Micro-exon e5 and its surrounding intronic motifs described above are conserved across vertebrates (**Fig. 4c**). The conservation extends to sequences flanking the 3’SS and 5’SS sequences. Notably, the AAG codon of e5 is maintained phylogenetically, despite there being another lysine codon, AAA.

The sequence surrounding micro-exon e5 is purine-rich (AGAAGG), suggesting it might be a purine-rich splicing enhancer recognized by SR proteins (Tacke and Manley, 1995; Yeakley et al., 1996; Tacke et al., 1998). However, analysis of RNA-seq data from knockdown experiments using shRNA targeting SRSF1 in both MCF7 cells and HepG2 cells (Du et al., 2021)(GSE80855, GSE80908) showed that SRSF1 depletion resulted in significant increases in e5 inclusion, from 20% to 36% in MCF7 and from 4% to 9% in HepG2, suggesting that SRSF1 binding represses e5 inclusion in these cell lines (**Fig. 4d**).

To address if SRSF1 binds near e5, we examined SRSF1 PAR-CLIP data, obtained from HeLa cells (Xiao et al., 2016). PAR-CLIP reads covered the upstream pyrimidine tract and 3’SS, ending with the 3’SS AG (**Fig. 4e**). These reads contain a classic T-to-C mutation characteristic of PAR-CLIP cross-link sites within the pyrimidine tract; we also see a T-to-G mutation between the pyrimidine tract and 3’SS. The former corresponds to the binding motif for SRSF1 RRM1, UCCC (Clery et al., 2021). The latter corresponds to the motif for SRSF1 RRM2 (aka pseudo-RRM or RRMH), GGA, shown both by SELEX and in NMR structures (Tacke and Manley, 1995; Clery et al., 2021).

The location of this verified SRSF1 binding site suggests that SRSF1 may compete with U2AF and/or U2 snRNP binding to mediate the observed splicing repression (**Fig. 4f**). Although SRSF1 is generally considered a splicing activator, it also promotes skipping of numerous alternative exons (Anczukow et al., 2015). Genome-wide analyses have revealed that SRSF1-mediated repression is more context-dependent than activation and may involve interactions with additional splicing regulators (Anczukow et al., 2015). In the case of RPS24 e5, the location of SRSF1 binding upstream of the micro-exon suggests that SRSF1 may interfere with recognition of the 3′ splice site, rather than acting through a conventional exonic regulatory element.

### Conventional RNA-seq alignment fails to reliably detect unannotated 3-nt exons

Detecting ultra-short exons presents substantial computational challenges because the standard assumptions used by splice-aware aligners break down as exon length shrinks. Annotated exons align readily to the reference genome because the aligner can anchor reads to known exon coordinates; in contrast, unannotated exons must be detected de novo from read sequence alone. Most splice-aware aligners, including STAR (Spliced Transcript Alignment to a Reference), rely on relatively long contiguous “seed” matches within each read to anchor alignments of RNA-seq data (Dobin et al., 2013; Yu et al., 2020). Because ideal seed lengths are ∼25 bp, a 3-nt exon contributes essentially no anchoring information and cannot support a unique de novo detection. Identical 3-nt sequences occur frequently across the genome (on average once every ∼64 bp), making unique placement nearly impossible without additional contextual information.

STAR further requires a minimum contiguous “overhang” on each side of a splice junction to call novel junctions (default recommendations ≥8-nt). Reducing this overhang threshold to permit 3-nt exons increases sensitivity but dramatically increases false-positives: short overhangs are easily satisfied by chance, sequencing errors, or mapping to paralogous/pseudogene loci, which is especially problematic in gene families with many near-identical processed pseudogenes (A. Dobin, pers. comm., July 2017). Thus, relaxing the contiguous sequence alignment parameter produces an unacceptably high false-positive rate and is an insufficient solution for reliable discovery of exons.

Together, these issues imply two requirements for robust detection of genuine 3-nt exons: (1) reduction of mapping ambiguity from paralogous/pseudogene sequences so that reads have a single high-confidence genomic target, and (2) incorporation of additional contextual evidence (for example, recurrent insertion signatures in CIGAR strings, reproducible splice-junction support across samples, canonical splice signals, and phylogenetic or ribosome-profiling evidence) to distinguish true micro-exons from mapping or sequencing artifacts. Motivated by these requirements and in the context of ribosome protein genes, we developed a combined strategy that (i) masks processed RP pseudogenes to reduce multimapping, (ii) uses a conservative two-pass STAR alignment to identify candidate short junctions, and (iii) inspects CIGAR insertion patterns and splice-site sequence context to validate candidate 3-nt exons.

Each RNA-seq read originates from a single genomic position, but the transcripts of authentic RP mRNAs share high sequence similarity with their corresponding pseudogenes, resulting in reads frequently mapping to both the authentic gene and its pseudogenes. Such multimapping distorts authentic RP transcript abundance and comparisons across RP mRNAs and, more importantly here, creates mapping artifacts due to often-truncated pseudogenes in the reference genome. For example, *RPS24* pseudogenes often end after exon e4, which specifically decreases mapping of reads to e4 and any downstream junction at the authentic locus.

As a basis for masking RP pseudogenes, we previously examined two histone modifications indicative of regions of active transcription, H3K4me3 and H3K27ac, using data from ENCODE (ENCODE_Project_Consortium, 2012; Gupta and Warner, 2014). Here, we extended this analysis for *RPS24* to include both chromatin marks and the most convincing characteristic, RNA polymerase II (Pol II) occupancy. Strong H3K4me3, H3K27ac, and Pol II signals were detected at the promoter of the authentic *RPS24* mRNA, whereas no signal above background was observed for *RPS24* pseudogenes (**Fig. 5a**). Promoters of all other annotated RP pseudogenes consistently showed either extremely weak or undetectable signals. We conclude that *RPS24* pseudogenes and, more broadly, all annotated RP pseudogenes, are not detectably transcribed in cell culture used for these studies.

**Figure 5.**
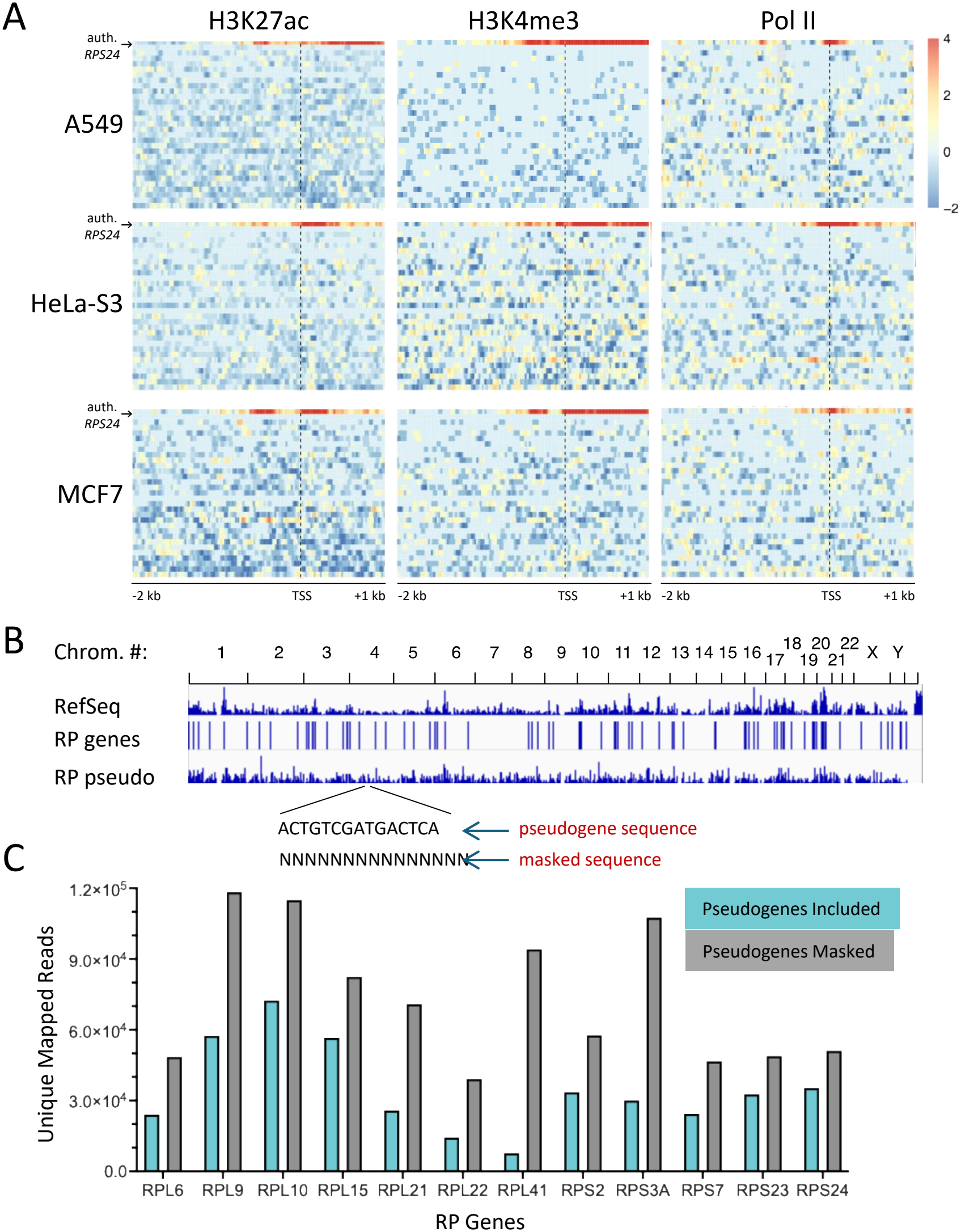
*RPS24* pseudogenes are not detectably transcribed and masking them from the reference genome results in higher accuracy of RNA-seq mapping. **(A)** The authentic *RPS24* gene shows robust H3K27Ac, H3K4me3, and RNA Pol II ChIP signals, which are marks of actively transcribing genes, whereas *RPS24* pseudogenes show minimal marks of transcription. For each panel, the top row represents ChIP-seq signals over the authentic *RPS24* gene, and the rows below represent the 30 *RPS24* pseudogenes. Data are shown for 3 cell lines: A549, HeLa-S3, and MCF7. Each row includes 2 kb upstream and 1 kb downstream relative to the TSS. For all marks, bin sizes are 10 bp. The dotted vertical line indicates the TSS. (note: some rows are zeroed because of genomic deletions.) (B) Distribution of RP genes and pseudogenes across the human genome. IGV was used to visualize tracks containing RP genes. Each vertical line represents the presence of RP genes or pseudogenes. Masking of these pseudogenes within a custom GTF reference genome file replaces them with an equal-size stretch of NNNNs. (C) Bar plot of lung tissue from Schroth Body Map data (Schroth, 2011) showing raw counts of RP genes when pseudogenes are included (turquoise) and when they are masked (grey). Uniquely mapped read counts for representative RP genes increase dramatically and non-uniformly when pseudogenes are masked, yielding more-accurate mRNA expression levels of RP genes.

Given the evidence that RP pseudogenes are not transcribed, to reduce multimapped reads we masked RP pseudogene sequences in hg19/mm9 genomes (Gupta and Warner, 2014). Masking replaces pseudogene sequences with “N” characters in the reference genome, thereby preventing read alignment to pseudogene loci and forcing RP-derived reads to map uniquely to the authentic gene (**Fig. 5b**). Indeed, when comparing read counts generated using an unmasked versus a pseudogene-masked genome, we observed a marked increase in uniquely mapped reads for RP genes in the masked condition, confirming the effectiveness of this strategy (**Fig. 5c**).

To overcome these challenges, we implemented a modified two-pass STAR alignment strategy using a minimum overhang setting of 5 nt. In the first pass, the annotation file provided STAR with a known, but rare, *RPS24* e4-e5 junction (at the time, the only e4-e5 junction in the GTF), whereas no downstream e5 junctions were known. At this stage, many reads that contained e5 failed to map and were discarded.

In the second pass, this rare e4-e5 annotation enabled STAR to identify previously unannotated junctions linking exon e5 to downstream exons. These novel unannotated junctions (e5-e6, e5-e7, and e5-e8) were characterized by a fortuitous, but common (Tavares et al., 2012), 5-nt contiguous sequence (AG|AAG, where | is the 3’SS) that satisfied STAR’s criteria for novel junction detection. Specifically, the last two nucleotides from the upstream exon e4 (AG) are identical to the last two nucleotides from the flanking intron (AG), such that all three novel junctions were identified as exonic |AGNNN sequence by STAR. Although two nucleotides in this overhang are contributed by the flanking intron rather than the upstream exon (**Fig. 6a,b**), STAR treated the junction as valid once supported by multiple reads. After incorporating these newly identified junctions into the annotation database and remapping the data, STAR recovered additional exon e5-containing reads with high confidence (see Materials and Methods).

**Figure 6.**
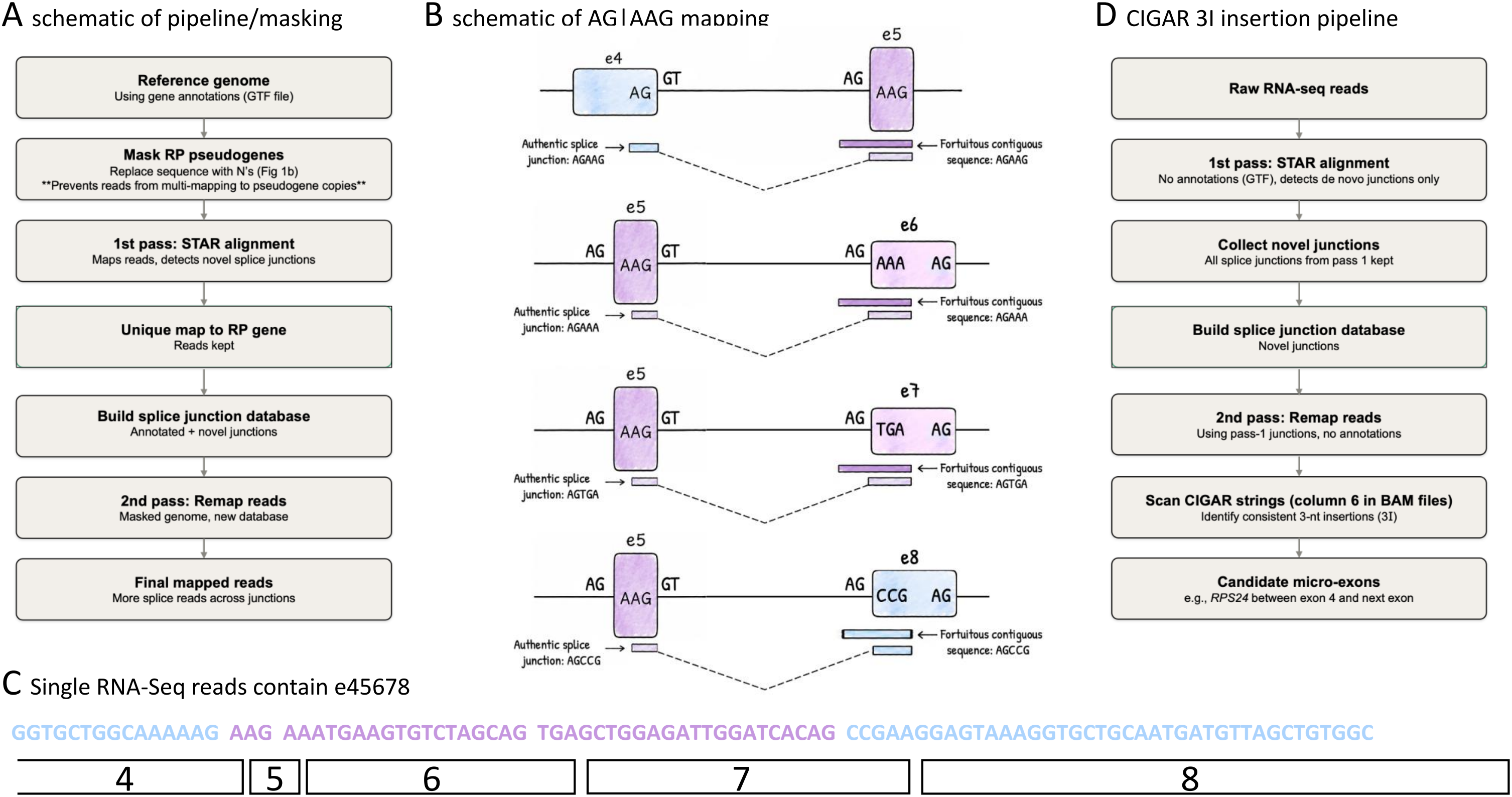
Modified RNA-seq alignment strategies for the detection of ultra-short micro-exons. (A) Schematic representation of the modified two-pass STAR alignment pipeline using a pseudogene-masked reference genome. RP pseudogene sequences were replaced with Ns to reduce multimapping and improve read alignment to authentic RP genes. Annotated and novel splice junctions identified during the first pass were used to construct a splice junction database for the second-pass alignment. (B) Fortuitous sequence similarity between authentic exon–exon junctions and contiguous genomic sequences in *RPS24*. The presence of identical AG dinucleotides at the ends of upstream exons and their corresponding downstream introns provides a 5-nt contiguous sequence that facilitates the detection of splice junctions involving the 3-nt micro-exon e5. (C) Representative sequence of a single RNA-seq read spanning exons e4–e8 of *RPS24*, providing direct evidence for the simultaneous inclusion of all three micro-exons (e5, e6, and e7). (D) Schematic representation of the annotation-independent approach for detecting candidate 3-nt micro-exons. RNA-seq reads were aligned using STAR without gene annotations, and novel splice junctions identified during the first pass were used for second-pass alignment. CIGAR strings from the resulting alignments were examined for recurrent 3-nt insertions (3I) as signatures of potential micro-exons missed by conventional alignment.

Consistent with this interpretation of the presence of e5, paired-end RNA-seq reads frequently contained exons e4, e5, e6, e7, and e8 together on single reads (**Fig. 6c**). Single reads containing e4-e5-e7-e8 and e4-e5-e8 were similarly observed in different human tissues (Schroth or E-MTAB, discussed below). These single reads provide direct evidence for exon e5 inclusion in multiple splice isoforms of *RPS24*.

### Annotation-independent alignment reveals a characteristic signature of *RPS24* e5

To develop a strategy by which this approach could detect ultra-short exons without any prior annotation, raw RNA-seq reads were aligned to the reference genome using the splice-aware aligner STAR in an annotation-independent mode (**Fig. 6d**). In the initial alignment (“first pass”), reads were mapped without providing any transcript annotation (i.e., no GTF file; see Methods for STAR parameters). STAR therefore identified splice junctions de novo based solely on sequence information. All splice junctions detected in this first pass were then incorporated into a second-pass alignment in which the raw sequencing reads were remapped using the junctions identified during the first-pass alignment. This two-pass strategy allows rarely recognized junctions obtained in the first pass to serve for alignment of the original RNA-seq reads in the second pass.

We examined BAM alignment CIGAR strings (column 6 in BAM file) for short insertion events within mapped reads. Insertions of three nucleotides (CIGAR “3I”) occurring consistently at the same genomic position were considered potential indicators of 3-nt micro-exons. This approach was particularly informative for the *RPS24* gene, which showed numerous splice junctions in our dataset.

Inspection of reads containing 3-nt insertions revealed that these events occurred reproducibly between annotated exon 4 and downstream exons of *RPS24*. Genomic sequence analysis of this region identified canonical splice signals flanking the candidate sequence, including recognizable 3′ and 5′ splice sites immediately flanking the three-nucleotide sequence (see below; **Fig. 4**). These features strongly suggested that the observed 3-nt insertion represented an authentic micro-exon rather than a mapping artifact.

### Genome-wide application identifies additional 3-nt exons

As an alternative approach to identify candidate 3-nucleotide micro-exons genome-wide without relying on existing gene annotations, raw RNA-seq reads from 32 E-MTAB tissues (Uhlen et al., 2015) were aligned to the human genome using the built-in two-pass mode of. STAR v2.7.1a, omitting GTF annotation entirely and using reduced-stringency splice junction detection parameters (--alignSJoverhangMin 3, --alignSJDBoverhangMin 3, --outSJfilterOverhangMin 30 3 3 3, --outSJfilterCountUniqueMin 3 1 1 1, --outFilterMismatchNoverLmax 0.05) to permit discovery of splice junctions flanking exons shorter than the overhang thresholds STAR applies by default (**Fig. 7a**). Splice junctions supported by ≥ one uniquely mapped read were extracted from each tissue’s resulting SJ.out.tab file, pooled across all tissues in the panel, and collapsed into a single non-redundant, de novo splice junction database independent of any transcript annotation.

**Figure 7.**
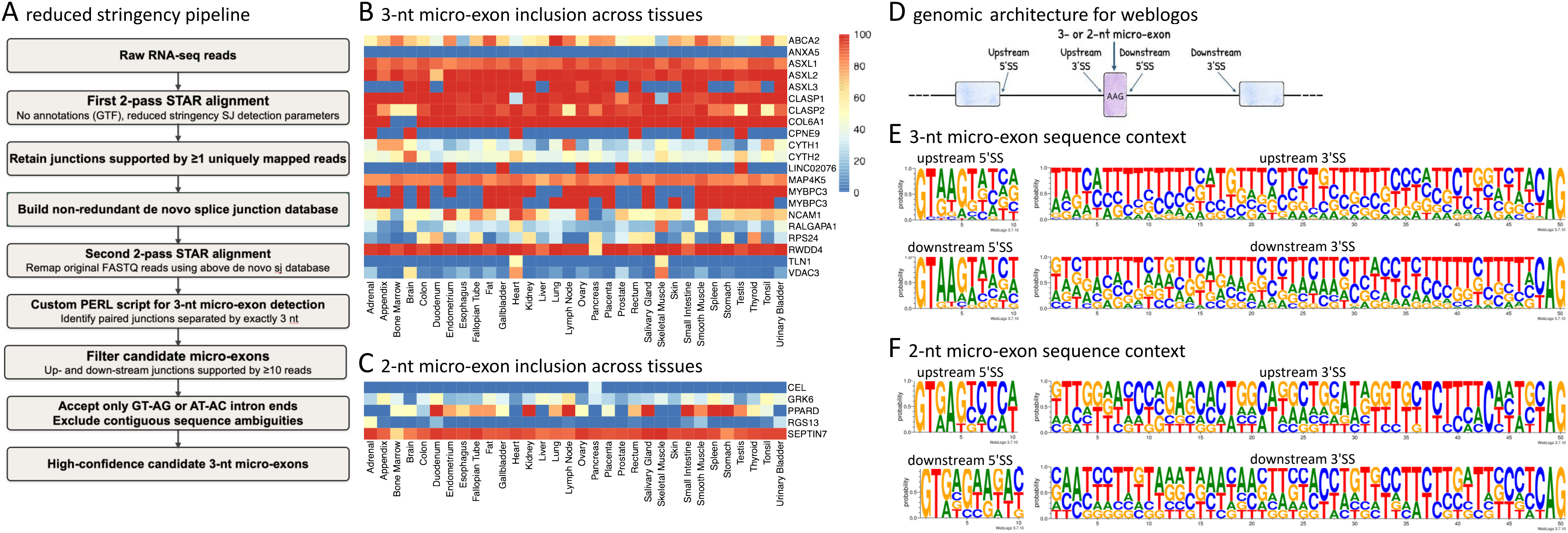
Inclusion of ultra-short exons varies across tissues. (A) Annotation-independent alignment pipeline for the detection of 3-nt micro-exons. RNA-seq reads were aligned using STAR with reduced-stringency splice junction detection parameters and without gene annotations. Splice junctions supported by at least one uniquely mapped read were pooled across tissues to generate a non-redundant de novo splice junction database, which was used for a second round of alignment. Candidate micro-exons were identified using a custom Perl script and filtered based on splice-site motifs, a minimum of 10 uniquely mapped reads supporting each flanking junction, and the absence of contiguous sequence ambiguities. (B-C) Heatmaps showing the inclusion levels of 21 high-confidence candidate 3-nt micro-exons (B) and five candidate 2-nt micro-exons (C) across human tissues from the E-MTAB-2836 dataset. Micro-exon inclusion levels are expressed as percent spliced-in (PSI), ranging from 0% (blue) to 100% (red). (D) Schematic representation of the genomic regions used to generate splice-site sequence logos. (E-F) Sequence logos showing the 5′ and 3′ splice-site sequence context of the upstream and downstream introns flanking 3-nt (E) and 2-nt (F) micro-exons. Both groups exhibit canonical splice-site motifs, with stronger polypyrimidine tracts observed for 3-nt micro-exons compared with 2-nt micro-exons.

Reads from each tissue were then remapped from the raw FASTQ files using a second round of STAR two-pass alignment, in which this combined, cross-tissue junction set was supplied directly via --sjdbFileChrStartEnd. These steps allowed junctions discovered in any tissue across the panel to inform alignment in every other tissue, increasing sensitivity to junctions with low read support in any single tissue while retaining stringent per-read mapping criteria (--outFilterMultimapNmax 1, --outFilterScoreMinOverLread 0.41, --outFilterMatchNminOverLread 0.41).

Candidate 3-nucleotide micro-exons were then identified from the resulting per-tissue SJ.out.tab files using a custom Perl script (see Methods). Splice junctions supported by fewer than two uniquely mapped reads, or lacking a recognized splice motif, were excluded. Remaining junctions on the same chromosome and strand were examined pairwise to identify cases in which the genomic distance between the end of one intron and the start of the next intron was exactly 3 nucleotides, consistent with a micro-exon flanked on both sides by canonical splicing. To minimize false positives arising from the permissive junction-detection parameters used at the beginning of the pipeline, we applied an additional filtering step: only candidate micro-exons supported by at least 10 unique reads at each of the two flanking splice junctions were retained as high-confidence candidates. This filtering was applied independently to each tissue, yielding a tissue-resolved catalog of candidate 3-nucleotide micro-exons supported by de novo splice junction evidence. Of these, we considered 21 to be high confidence.

We also looked for 2I CIGAR strings at additional genomic locations within the read alignments and obtained 5 high-confidence candidate 2-nt micro-exons using the above approach. Both 3-nt and 2-nt candidate micro-exons are provided in **Supplemental Table S3** and **Fig. 7b,c**.

### Ultra-short exon inclusion varies among tissues and genes

3-nt micro-exons identified here show differential expression across different tissues, with some being almost constitutively included (e.g., *CLASP1*, *ASXL1*, *ASXL2*) and others being almost constitutively excluded, except for one or two tissues (e.g., *PRH1*, *PRB1*, *CPNE9*) (**Fig. 7b**). Several exhibit extensive heterogeneities of inclusion (e.g., *ABCA2*, *NCAM1*, *RPS24*). Among the micro-exons identified in our analysis, several have been previously reported (Parada et al., 2026), while others appear to be novel. Notably, we identified a potentially novel micro-exon in *ASXL3* (unannotated in hg19, annotated in hg38), highlighting the ability of our approach to detect previously unreported splicing events. 2-nt micro-exons also show wide variability in inclusion. For example, *SEPTIN7* is strongly included in almost all tissues, *CEL* is excluded in almost all, and *PPARD* is highly heterogeneous in inclusion (**Fig. 7c**).

Splicing signals both upstream and downstream of candidate micro-exons were visually inspected. To depict the overall splice signal strength, we created weblogos depicting upstream 5’ and 3’ splice site sequence and downstream 5’SS and 3’SS sequences (**Fig. 7d,e,f**). For 3-nt micro-exons we observed YAG 3’SS with strong pyrimidine-rich tract for both upstream and downstream introns. The 5’SS for both upstream and downstream introns also show canonical U1 binding motifs. For 2-nt micro-exons, we observed a strong YAG 3’SS, but weaker pyrimidine-rich tracts than seen for 3-nt micro-exons. Upstream intron 3’SS are rich in Gs, suggestive of G-quadraplexes that have been implicated in alternative splicing (Georgakopoulos-Soares et al., 2022; Peynet et al., 2026).

## DISCUSSION

Ultra-short exons represent an extreme challenge for transcriptome analysis because their lengths approach or fall below the sequence requirements used by conventional splice-aware alignment algorithms. Investigation of an unusual 3-nt micro-exon in *RPS24* led us to develop complementary computational approaches for detecting such exons and, ultimately, to identify candidate 2- and 3-nt micro-exons across the human transcriptome (from E-MTAB-2836). Our genome-wide, annotation-independent analysis identified 21 high-confidence 3-nt micro-exons, together with 5 high-confidence 2-nt micro-exons. Ultra-short micro-exons have also been recently identified in brain using a different, machine learning, algorithmic approach (Parada et al., 2026). Thus, ultra-short exons do not appear to be rare; rather, they represent a class of RNA-processing events that has been systematically underrepresented by conventional RNA-seq analysis and transcript annotation.

The difficulty in detecting these exons arises from a fundamental limitation of short-read alignment. Splice-aware aligners require sufficient contiguous sequence adjacent to a splice junction to distinguish genuine splicing from fortuitous sequence matches. A 2- or 3-nt micro-exon provides essentially no unique sequence information with which to anchor an alignment and simply reducing the minimum junction overhang increases the number of false-positive alignments. This problem is particularly severe for genes with highly homologous paralogs or processed pseudogenes, as illustrated by *RPS24*. Masking RP pseudogenes substantially reduced mapping ambiguity and allowed reads derived from authentic RP transcripts to be assigned more confidently to their genomic loci.

The behavior of *RPS24* e5 during alignment provided a model case for detecting this class of micro-exons. Reads containing e5 can appear as 3-nt insertions within otherwise confidently aligned reads, producing a characteristic 3I CIGAR signature. In *RPS24*, these insertion-containing reads occur reproducibly at the same position and are supported independently by splice junctions, canonical splice-site sequences, and reads spanning multiple downstream exon combinations. This observation suggests a general principle: when an exon is too short to serve as an independent alignment anchor, its sequence may be retained in the alignment as a short insertion between longer, uniquely mapped sequences. Short insertions can therefore serve as signatures of sequences that conventional alignment failed to recognize as exons.

A complementary strategy was to relax the initial splice-junction detection parameters and then use the resulting junctions to re-map the initial raw reads. Importantly, this analysis was performed without a transcript annotation (no GTF file). Junctions identified independently across 32 tissues were pooled to generate a cross-tissue junction database and used for a second round of alignment. Candidate ultra-short exons were subsequently defined by pairs of splice junctions on the same strand separated by precisely two or three genomic nucleotides and filtered for canonical splice motifs and uniquely mapped reads.

The identification of candidate 2-nt and 3-nt exons is notable, because exons of this size contain essentially no sequence information capable of specifying genomic location, making their recognition entirely dependent upon the surrounding splice sites and intronic features. The high-confidence set is supported by uniquely mapped junctional evidence (≥10 unique junction reads), but validation will be required to establish biological significance. The catalog generated here (**Supplemental Table S4**) should provide both a resource for validation and a set of candidate exon coordinates that can be incorporated into annotation-assisted analyses of independent RNA-seq datasets.

*RPS24* provides a well-supported example to assess the biological significance of an ultra-short exon. Among the 89 RP and RP-like genes examined, most showed no detectable alternative splice events and only a small number showed more than one, whereas *RPS24* was a clear outlier, with four alternative splice events downstream of exon 4. These events generate six detectable transcripts through alternative use of three consecutive micro-exons, e5, e6 and e7. Moreover, e5 inclusion varies strikingly among tissues in both human and mouse, ranging from high inclusion in thyroid and heart to nearly complete exclusion in several other tissues (thymus, skeleton, testes), suggesting that e5 is a regulated component of the *RPS24* transcript.

The regulation of e5 illustrates how recognition of ultra-short exons may differ from classical exon definition. Although the e5 region is purine-rich, depletion of SRSF1 increases rather than decreases e5 inclusion in both MCF7 and HepG2 cells. SRSF1 PAR-CLIP reads overlap the upstream pyrimidine tract and 3′ splice-site region, including sequences corresponding to established SRSF1 RNA-binding motifs. One model is that SRSF1 occupancy near the 3′ splice site interferes with recognition by U2AF and/or subsequent U2 snRNP recruitment. In this context SRSF1 would act as a repressor rather than as the classical enhancer of exon inclusion.

The six observed *RPS24* transcripts are predicted to generate at least four RPS24 protein isoforms differing at their C-termini. Because this region is exposed on the ribosome surface and enriched in lysine residues, alternative splicing could alter interactions or post-translational modification of RPS24. One isoform contains a C-terminal KPKE sequence compatible with a SUMOylation consensus motif, although whether RPS24 is modified at this site and whether the alternative isoforms have distinct biochemical functions remain to be established. The strong tissue specificity of the splice patterns nevertheless raises the possibility that RPS24 isoform composition contributes to tissue-dependent ribosome heterogeneity.

A question raised by this study is how many of the newly identified ultra-short exons have biological functions. These exons may have diverse effects, including adding or removing amino acids, altering the protein reading frame, introducing stop codons, or affecting noncoding transcripts. Broadly, our findings highlight an important limitation of transcriptome annotation: 2- and 3-nt exons provide too little sequence to be reliably detected by conventional alignment methods and therefore may be missed even in well-studied genes. By using short insertion signatures and pairs of independently supported splice junctions to identify their boundaries, our approach provides a way to detect these ultra-short exons in existing RNA-seq datasets. The resulting catalog should facilitate their analysis in other datasets and help determine how often ultra-short exons contribute to regulated transcript and protein diversity.

In summary, *RPS24* e5 provides a well-supported example of a conserved, regulated and translated 3-nt micro-exon. *RPS24* e5 shows an unexpected degree of alternative splicing within the otherwise mostly constitutively spliced ribosomal protein genes. The computational principles uncovered through analysis of *RPS24* enabled annotation-independent identification of a broader population of candidate 2- and 3-nt exons. Characterization of these newly identified ultra-short exons should reveal whether, like *RPS24* e5, they provide an additional layer of regulated transcript and protein diversity.

## CODE AND DATA AVAILABILITY

Bioinformatic pipelines are available upon request.

## SUPPLEMENTARY DATA

Supplementary Data consist of one supplementary figure and one Excel file containing four Tables.

## ACKNOWLEDGEMENTS

This paper is dedicated to the memory of our terrific colleague, mentor, scientific neighbor, and friend, Jon Warner.

## AUTHOR CONTRIBUTIONS

Conceptualization: V.G., C.C.Q., D.S., M.J.G., and J.R.W.; Methodology and Investigation: V.G., B.K., C.C.Q., and J.R.W.; Software: V.G.; Data curation and Analysis: V.G. and B.K.; Writing: V.G. and C.C.Q.; Funding acquisition and Supervision: C.C.Q. To improve conciseness in portions of this manuscript, during the preparation of this work the authors used ChatGPT5.6 Sol. After using this tool, the authors fully reviewed and edited the content as needed and take full responsibility for the content of the publication.

---

**Supplemental Figure S1.**
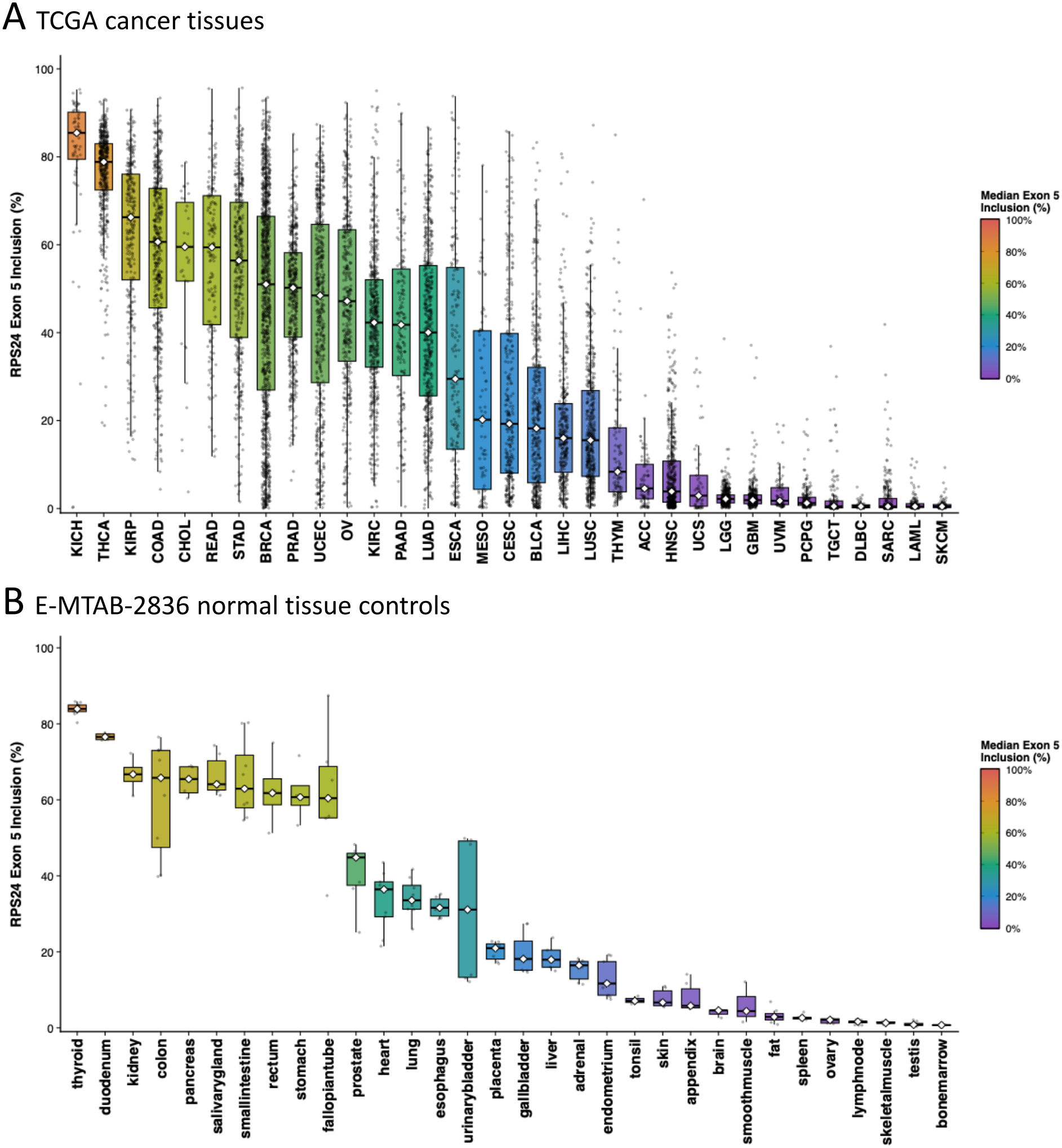
Inclusion of the *RPS24* 3-nt micro-exon across TCGA tumor types and normal tissues. (A-B) Boxplots showing the distribution of *RPS24* exon 5 (e5) inclusion levels across 33 tumor types from The Cancer Genome Atlas (TCGA) (A) and normal human tissues (E-MTAB-2836) (B). Micro-exon inclusion levels are expressed as percent spliced-in (PSI). Each gray dot represents an individual sample, and the boxes represent the interquartile range. Tumor types and normal tissues are ordered by decreasing median e5 inclusion levels. Box colors indicate median inclusion levels, ranging from purple (low inclusion) to red (high inclusion). The wide variation in e5 inclusion across tumor types and normal tissues highlights the tissue-dependent alternative splicing of *RPS24*.

